# DeRep and DeRepS: Two endogenous parvoviral-derived proteins with antiviral activity are encoded in the same mRNA

**DOI:** 10.64898/2026.12.28.777107

**Authors:** Pablo Lobos-Ávila, Leandro Fernádez-García, Angélica Bravo, Francisca C. Bronfman, Fernando J. Bustos, Robert J. Gifford, Gloria Arriagada

## Abstract

Endogenous parvoviral elements (EPVs) are genomic sequences derived from ancestral parvoviral infections that occur in germ line or early embryos. In *Octodon degus* (degu), the locus *EPV-Dependo.43ODegus*, derived from an ancestral parvoviral Rep gene, encodes the protein DeRep with antiviral activity. Here, we detected by western blot the protein DeRep and a smaller protein (DeRepS) in the liver of three degu. *In vitro* transcribed and translated mRNA as wells as cell extract transfected with plasmids encoding DeRep with C-terminal tags, confirm that both proteins are expressed from the same mRNA. Analysis of the DeRep coding sequence and site-directed mutagenesis revealed DeRepS start codon. Additionally, we identified that the DeRep mRNA contains a 5′ untranslated region (5′UTR) of 102 nt that encodes an upstream open reading frame. Our results strongly suggest that the dual synthesis of DeRep and DeRepS is a strictly regulated process likely driven by cap-dependent ribosomal leaky scanning (DeRep) coupled with termination-reinitiation and possibly a degree of shunting or non-linear scanning (DeRepS). More importantly, our results show that both proteins can individually restrict MVM replication. To our knowledge, this study provides the first evidence of a *rep*-derived endogenous viral element utilizing alternative translation initiation to govern its expression. This reveals a new layer of complexity in the domestication of viral genetic elements: the host actively controls their expression by alternative translation initiation mechanisms to maximize and diversify the EPV proteomic output.

## INTRODUCTION

The genomes of extant species harbor a wide array of viral-derived genetic sequences or endogenous viral elements (EVEs). EVEs arise when infection of gametes or early embryonic cells leads to the integration of viral sequences into the chromosomal DNA, if these integration events escape evolutionary purging, they can become fixed in the host population and transmitted across generations, ultimately becoming permanent genomic components [1–3]. Although most of the characterized animal EVEs originate from retroviruses, due to their obligatory integration step, it is well established that non-retroviral viruses encompassing diverse genome types have also generated EVEs via mechanisms such as non-homologous recombination or retrotransposition [1–8].

Far from being mere inert genetic remnants, EVEs are the genetic fossil record of ancient viral infections [4, 9–12]. Even more, many EVEs have been co-opted or exapted by the host to perform physiological functions [13–17]. The most striking example of this evolutionary exaptation are the syncytin proteins, where the retroviral envelope (*env*) gene has been domesticated to mediate cell membrane fusion, a crucial process for the formation of the syncytial layer of the placenta [13]. Similarly, EVEs derived from non-retroviral viruses fulfill relevant cellular roles, such as the endogenous bornaviral element *hsEBLN-2* in humans. This element encodes the E2 protein, derived from the nucleoprotein of the Borna disease virus, which has acquired a mitochondrial localization signal, and interacts with proteins that regulate apoptosis [18].

Among single-stranded DNA viruses (ssDNA), parvoviruses have also generated endogenous parvoviral elements (EPVs), representing viral genomes, genes or fragments of genes in the genomes of various species [3–6, 9, 10, 19–23]. Parvoviruses are characterized by a compact genome of 3.9 to 6.3 kb harboring two main genes: *NS/rep*, which encodes the non-structural replication proteins, and *VP/cap* which encodes structural capsid proteins. In mammals near complete *NS/rep* derived EPVs with open reading frames (ORF) have been found in at least four mammals: degu, chinchilla, African and Asian elephant [3, 19, 24], and transcription of those genes has been demonstrated in degu and Asian elephant [19, 24]. In the genome of the rodent *Octodon degus* (degu) we identify the *EPV-Dependo.43-ODegus* locus; this locus is actively expressed in multiple tissues as both, transcript and as protein (DeRep) [19, 25]. When expressed in mouse cell lines the protein DeRep potently restricts the replication of the protoparvovirus minute virus of mice (MVM) [25].

In degu samples, western blot analyses using two antibodies against DeRep revealed two bands, corresponding to the full-length protein (508 amino acids) and a minor band migration around the 25 kDa marker [25]. Parvoviruses maximize their limited coding capacity by employing multiple strategies such as alternative promoters, RNA splicing, and strict translational control via canonical translation and leaky scanning to produce all the proteins needed for their replication [26–28]. The dependoparvovirus ancestral lineage of DeRep [19], provides a strong evolutionary rational for a dual expression pattern of the *EPV-Dependo.43-ODegus* mRNA. Dependoparvovirus, such as the well-characterized adeno-associated virus 2 (AAV2), extensively rely on the production of multiple Rep isoforms encoded in the same reading frame-including Rep78, Rep68, Rep52 and Rep40-that orchestrate distinct stages of their replication cycle, including DNA replication, gene expression and genome packaging [29–32]. The expression of these Rep isoforms is controlled using alternative promotor as well as alternative splicing [33, 34]. It is then plausible that endogenized parvoviral elements could also synthesize isoforms of the EPV with intact coding sequences.

For any protein to be synthesized—whether encoded by co-opted host sequences, such as EPVs, or its host—its expression depends fundamentally on the precise decoding of transcripts by the cellular translation machinery. In canonical eukaryotic translation initiation, the 43S pre-initiation complex (PIC)-the 40S ribosomal subunit, eIF2-GTP, Met-tRNAi, and the eukaryotic initiation factors eIF1, eIF1A, eIf3 and eIF5-is recruited to 5’ cap (m7GpppN) via the heterotrimeric eiF4F complex (eIF4E, eIF4G1, and eIF4A). The PIC migrated linearly in a 5’to 3’ direction until it encounters the first AUG codon, where codon-anticodon pairing induced the dissociation of eIF1, the hydrolysis of eIF2-bound GTP, and the recruitment of the 60S ribosomal subunit to initiate polypetide synthesis [35–38]. Because ribosomal entry is strictly 5’-end-dependent, eukaryotic mRNA are predominantly monocistronic [39]. However, both cellular organisms and viruses bypass the “first-AUG rule” to express multiple proteins or isoforms from a single mRNA [35, 40–42].

Although we identified a putative smaller DeRep-derived product and potential start codons within the DeRep coding sequence, the mechanism underlying its synthesis remains unknown. Here we investigated the mRNA translation mechanism governing the expression of the *EPV-Dependo.43-ODegus* locus using complementary *in vitro* and *ex vivo* approaches. Our results strongly suggest that the dual synthesis of DeRep and DeRepS is a strictly regulated process likely driven by cap-dependent ribosomal leaky scanning (DeRep) coupled with termination-reinitiation and possibly a degree of shunting or non-linear scanning (DeRepS). More importantly, our results also show that both proteins can individually restrict MVM replication.

## MATERIAL AND METHODS

### Cell culture and generation of stable cell lines

Human embryonic kidney cells (HEK293T) were used for transient expression analysis and viral particle production. Mouse embryonic fibroblast cells (NIH3T3) were used for transient expression analysis, luciferase and infection assays. All cell lines were maintained at 37 °C with 5% CO_₂_ in Dulbecco’s modified Eagle medium (DMEM) supplemented with 10% fetal bovine serum, 100 IU/mL penicillin, and 100 μg/mL streptomycin. Stable NIH3T3 cell lines were cultured under the same conditions with the addition of puromycin 1 µg/mL.

Stable cell lines were generated by lentiviral (LV) transduction. LV particles were produced by co-transfecting HEK293T cells with 5 µg of pMD.G (encoding the vesicular stomatitis virus glycoprotein, VSV-G), 5 µg of p8.91 (encoding HIV-1 Gag-Pol), 2.5 µg of pRSV-Rev, and 10 µg of the corresponding pLVX construct (pLVX-IRES-Puro, pLVX-3xFLAG-DeRepS-IRES-Puro, pLVX-3xFLAG-DeRepS-IRES-Puro and pLVX-3xFLAG-DeRepΔS-IRES-Puro) using polyethyleneimine (PEI; 8 mg/ml) at a 3:1 ratio (PEI:DNA). Viral supernatants were collected 48 h after transfection, filtered through a 0.22 µm filter, and used to transduce NIH3T3 cells. Twenty-four h post-transduction, selection with puromycin (1 µg/mL) was started.

### Determination of the 5’untranslated region of *EPV-Dependo.43-Odegus* mRNA

The 5’ untranslated region (5′UTR) of DeRep mRNA was identified using the 5′ RACE System for Rapid Amplification of cDNA Ends, version 2.0 (ThermoFisher Scientific, cat. num. 18374058), according to the manufacturer’s instructions. Briefly, total RNA was reverse transcribed using the gene-specific primer GSP1-DeRep (5’-tatggaacccgccattccactgtg-3’) to generate cDNA containing the known 388-bp DeRep ORF region proximal to the 5′UTR. After RNase treatment to remove residual RNA, an homopolymeric tail was added to the 5′ end using terminal deoxynucleotidyl transferase (TdT). PCR amplification was performed using the abridged anchor primer (AAP) and GSP1-DeRep. A nested PCR was conducted using GSP2-DeRep (5’-ggattgctaccaccgagtggactct-3’) and abridged universal amplification primer (AUAP). The PCR product obtained with GSP2-DeRep and AUAP was cloned into the pGEM-T Easy vector system (Promega, cat. num. A1360) following the manufacturer’s instructions and submitted for Sanger sequencing to determine the DeRep 5′UTR sequence.

### Plasmids, cloning and site-directed mutagenesis

The infectious molecular clone of Minute Virus of Mice (MVM) pdBMVp [43], was kindly provided by Dr. Peter Tattersall, pcDNA3xFLAG-DeRep and pLVX-3XFLAG-DeRep-IRES-PURO were previously described [20, 25]. The empty vector pQCXIP-Myc-His was a gift from Dr. Steven P. Goff (Columbia University). The bicistronic dual-luciferase reporter vector containing the HIV-1 or Poliovirus internal ribosomal entry site (IRES), dl HIV-1 IRES and dl PV IRES, the reporter vector encoding firefly luciferase under the control of the SV40 promoter msFluc, and the plasmid encoding the L protease of the Foot and Mouse Disease Virus pFMDV-Leader protease were kindly provided by Dr. Marcelo Lopez-Lastra (Pontificia Universidad Católica de Chile) and were previously described [44–46].

To generate the construct pcDNA-DeRep-FLAG that contains the native 5’UTR and DeRep coding sequence (CDS) with a C-terminal FLAG, the CMV promoter, and a minimum T7 promoter for *in vitro* transcription, the sequence containing the 5’UTR and DeRep coding sequence was amplified from *Octodon degus* genomic DNA using the primers UTRDeRepNheI_F (5′-aaatttgctagcgactcatgtgtcatcacgttctgagcca-3′) and DeRep1FLAGXhoI_R (5′-aatttctcgagatctacttgtcgtcatcgtctttgtagtcgagggcgcactttttccacaggcctggtat-3′). The PCR product was digested with NheI and XhoI and ligated into pcDNA3 digested with the same enzymes.

To generate the pQCXIP-DeRep-Myc-His vector, which contains the native Kozak context of DeRep and a C-terminal Myc-His tag under the control of the CMV promoter, the coding sequence of DeRep was amplified from pcDNA3XFLAG-DeRep with the primers DeRepCG-NotI (5’-atagcggccgccagcatggtgcagttttatgag-3’) and DeRep-XhoInonstopR (5’-atactcgaggagggcgcactttttccac-3’). The PCR product and the pQCXIP-Myc-His vector were digested with NotI and XhoI and then ligated to generate the final construct.

To generate the Renilla luciferase reporter construct pDeRepRLuc, the fragment 5′UTR-DeRep without the stop codon was PCR amplified from pcDNA-DeRep-FLAG using the primers 5′UTRDeRepHindIII_F (5′-taagctttgactcatgtgtcatcacgttctgagcca-3′) and DeRepNoStopXhoI_R (5′-aaatttctcgaggagggcgcactttttccacaggcctggtat-3′). In parallel, the fragment coding sequence of Renilla luciferase lacking the initiation codon, was PCR amplified from the dl HIV IRES vector using the primers RLucNoStart_F (5′-A aatttctcgagacttcgaaagtttatgatccagaacaaagg-3′) and RLucStop_R (5′-aattttctagattattgttcatttttgagaactcgc-3′). The PCR products were verified by agarose gel electrophoresis, purified, and digested with HindIII and XhoI or XhoI and XbaI, respectively, and ligated into dl IRES HIV vector digested with HindIII and XbaI. The frame-shifted constructs pDeRep+1RLuc and pDeRep+2RLuc, were generated by PCR amplification of the 5′UTRDeRep contained in pDeRepRLuc with the primer 5′UTRDeRepHindIII_F in combination with DeRepNoStop+1XhoI_R (5′-aaatttctcgagtgagggcgcactttttccacaggcctggtat-3′) or DeRepNoStop+2XhoI_R (5′-A aatttctcgagttgagggcgcactttttccacaggcctggtat-3′), respectively. The PCR products and pDeRepRLuc were digested with HindIII and XhoI and ligated to generate the frameshifted constructs.

To generate the 5’UTR truncated constructs 50-DeRep-FLAG, and the 5’UTR extended 200-DeRep-FLAG, and 300-DeRep-FLAG, PCR amplification was performed from *Octodon degus* genomic DNA using the forward primers 50DeRepNheI_F (5′-aaatttgctagctggaggcaggcaagagaatcactgctt-3′), 200DeRepNheI_F (5′-aaatttgctagcaaatggccagggcgacaaggagaattc-3′), or 300DeRepNheI_F (5′-aaatttgctagcaaaacgaaagtgcaacttgaaacaatg-3′), respectively, in combination with the reverse primer DeRep1FLAGXhoI_R. The PCR products were digested with NheI and XhoI and ligated into pcDNA-3XFLAG digested with the same enzymes.

To obtain the lentiviral plasmid pLVX-3xFLAG-DeRepS-Puro, we first generated pcDNA-3XFLAG-DeRepS. For this, the coding sequence of DeRepS was PCR amplified from pcDNA-3XFLAG-DeRep using the primers DeRepS-HindIII-F (5′-aaatttgctagcaagcttatgacccaaaatcggatctaccagatcttc-3′) and DeRep-XhoI-R (5′-atctcgagctagagggcgcactttttcc-3′). The PCR product was purified, digested with HindIII and XhoI, and ligated into pcDNA-3XFLAG digested with the same enzymes. Then, the coding sequence of 3XFLAG-DeRepS was amplified from pcDNA-3XFLAG-DeRepS using the primers XhoI-FLAG-start-F (5′-tatactcgagatggactacaaagaccatga-3′) and DeRep-NotI-R (5′-atatgcggccgcctagagggcgcactttttcc-3′). The PCR product was purified, digested with XhoI and NotI, and ligated into pLVX-IRES-PURO previously digested with the same enzymes.

Site-directed mutagenesis was performed using the QuikChange XL Site-Directed Mutagenesis Kit (Agilent Technologies, cat. num. 200517) according to the manufacturer’s instructions. AUG-L was first mutated to the nucleotide sequence CUC using primers AUGLmut-CUC-F (5′-ggggacagagccatcagcctcgtgcagttttatgagctg-3′) and AUGLmut-CUC-R (5′-cagctcataaaactgcacgaggctgatggctctgtcccc-3′), generating pDeRepRLuc-M/S1/S2. AUG-S1 and AUG-S2 were independently mutated in the parental pDeRepRLuc vector to generate pDeRepRLuc-L/M/S2 and pDeRepRLuc-L/S1/M, with the primers AUGS1mut-CUC-F (5′-cggcccctccggaaaacctcacccaaaatcggatctaccag-3′) and AUGS1mut-CUC-R (5′-ctggtagatccgattttgggtgaggttttccggaggggccg-3′) or AUGS2mut-CUC-F (5′-ggatctaccagatcttcgacctcaatggctacgatccactt-3′) and AUGS2mut-CUC-R (5′-aagtggatcgtagccattgaggtcgaagatctggtagatcc-3′), respectively. The pDeRepRLuc-M/S1/S2 construct was used as template to mutate AUG-S1 using primers AUGS1mut-CUC-F and AUGS1mut-CUC-R to obtain pDeRepRLuc-M/M/S2, and this plasmid was used then as template to mutate AUGS-2 with the primers AUGS2mut-CUC-F and AUGS2mut-CUC-R to generate the triple mutant pDeRepRLuc-M/M/M. pDeRepRLuc-M/S1/S2 was used a as template to mutate AUGS-2 with the primers AUGS2mut-CUC-F and AUGS2mut-CUC-R to generate the triple mutant pDeRepRLuc-M/S1/M. Finally, pDeRepRLuc-L/S1/M was used a as a template to mutate AUG-S1 with the primers AUGS1mut-CUC-F and AUGS1mut-CUC-R to generate pDeRepRLuc-L/M/M. To generate pLVX-FLAG-DeRepΔS-IRES-PURO, the DeRepS translation initiation codon was mutated to CUC in the pLVX-FLAG-DeRepS-IRES-PURO vector using primers AUGSmut-CUC-F (5′-cggcccctccggaagacctcacccaaaatcggatctaccag-3′) and AUGSmut-CUC-R (5′-ctggtagatccgattttgggtgaggtcttccggaggggccg-3′. All the mutations were verified by Sanger sequencing.

### *In vitro* transcription and translation

For *in vitro* transcription pcDNA-50DeRepFLAG, pcDNA-DeRepFLAG, pcDNA-200DeRepFLAG, and pcDNA-300DeRepFLAG plasmids were linearized using XhoI. RNA was synthesized using the mMESSAGE mMACHINE T7 Transcription Kit (Thermo Fisher Scientific, cat. num. AM1344) according to the manufacturer’s instructions. Polyadenylation of the synthesized RNA was performed using the Poly(A) Tailing Kit (Thermo Fisher Scientific, cat. num. AM1350) following the manufacturer’s recommendations. Following transcription, RNA samples were treated with 2 U of Turbo DNase (Thermo Fisher Scientific, cat. num. AM2238) for 30 min at 37 °C. The RNA was then precipitated by incubation with 2.5 M LiCl for 1 h at −20 °C and centrifuged at 13000 g for 1 h at 4 °C. The resulting pellet was washed twice with 70% ethanol at 4 °C by centrifugation at 13000 g for 5 min, air-dried, and resuspended in 50 µL of nuclease-free water. RNA concentrations were determined spectrophotometrically. RNA integrity was assessed by electrophoresis in a 1% agarose gel using formamide as a denaturing agent in the loading buffer.

To obtain the mRNA of FMDV Proteae L pFMDV-Leader protease, was linearized with XhoI and *in vitro* transcribed as described above.

*In vitro* translation experiments were performed using the cell-free system nuclease-treated RRL (Promega Corporation, cat. num. L4960) with standard salt concentrations (79 mM KCl and 0.5 mM MgOAc_2_). The translation of 50DeRep-FLAG, UTR-DeRep-FLAG, 200DeRep-FLAG, and 300DeRep-FLAG mRNAs was performed using 1 ng of RNA per reaction in 50% (*v*/*v*) RRL at 30 °C for 90 min.

### Western blotting

To analyse the expression of DeRep in degu liver, the cadaver of three *O. degus* were kindly donated by Dr. Adrian Palacios from the (Universidad de Valparaiso, Chile). All experiments were performed according to the protocol approved by the Bioethical Committee of Universidad Andres Bello (Acta 002/2018). Protein lysates were obtained as previously described [25] and 30 µg of protein were used for western blot assays using mouse αDeRep 120 1:500, mouse αDeRep 121 1:500 reported previously by us [25] or rabbit anti-GAPDH (Cell Signaling Technology, cat num. 14C10,) 1:10000.

To analyse the expression of DeRep-FLAG produced by *in vitro* transcription and translation 20 μl of the reticulocyte lysate translation reaction was used for western blot assays with α-FLAG M2 (Sigma cat. num. F1804,) 1:1000, or α-FLAG M2 and α-eIF4G (Santa Cruz Biotechnology cat. num. sc-11373) 1:1000.

To analyse the cellular expression of DeRep with C-terminal tags 5×10^6^ HEK293T cells were transfected with 1 μg pcDNA-DeRep-FLAG or pQCXIP-DeRep-Myc-His and expression was allowed for 48 h. Cells were lysed in NP-40 lysis buffer (20mM Tris pH8.0, 137 mM KCl, 10% glycerol, 1% NP-40, 0.5mM DTT and protease inhibitors) for 30 min on ice, centrifuged at 13000 g for 20 min at 4°C, and the supernatant was collected and quantified. 30 μg of proteins was used for western blot analysis with α-FLAG M2 1:1000, α-Myc-tag (Cell Signalling cat. num. 9B11) 1:2000 or anti-GAPDH 1:10000.

For western blot analysis of cells transfected with luciferase reporter plasmids, 15 μl of each triplicate well was mixed, total protein was quantified and 30 μg of each lysate was used for the SDS-PAGE. The western blot was performed using α-DeRep121 1:500, or with α-eIF4G 1:1000 and α-eIF4E (Santa Cruz Biotechnology cat. num. sc-271480) 1:1000.

To analyse the stable expression of DeRep and DeRepS in NIH3T3 cells, extracts from FLAG-DeRep, FLAG-DeRepS, FLAG-DeRepΔS, or empty vector were obtained as described above, and 30 μg of proteins was used for western blot on independent membranes with α-DeRep121 (1:500), α-FLAG M2 (1:1000) or anti-GAPDH (1:10000).

Total protein concentration was determined using the Bio-Rad Protein Assay (Bio-Rad Laboratories, Inc. cat. num. 5000006) based on the Bradford method; protein extracts were separated by SDS-PAGE using 12% or 10% acrylamide gels and transferred onto PVDF membranes for 2h at 200 mA. For all western blots the secondary antibodies were α-mouse IgG-HRP (Jackson Immunoresearch cat.num. 115-035-003) and α-rabbit IgG-HRP (Jackson Immunoresearch cat. num. 111-035-003), both at a dilution of 1:5000. Protein detection was performed using SuperSignal™ West Pico Chemiluminescent Substrate (Thermo Fisher Scientific, cat. num. 34577) and exposure to autoradiography film.

### Luciferase reporter assays

To evaluate pDeRep-RLuc, pDeRep+1-RLuc, pDeRep+2-RLuc or pDeRepRluc mutant constructs reporter activity, 3×10^4^ NIH3T3 cells/well were seeded in 48-well plates, 24 h later were co-transfected with 250 ng of the corresponding pDeRep-RLuc plasmid and 50 ng of msFLuc. Twenty-four h post-transfection, cells were lysed with 60 μl of Passive Lysis Buffer from the Dual-Luciferase® Reporter Assay System (Promega, cat. num. E1960) and 40 μl of lysate was used to measure firefly and renilla activity as indicated by the manufacturer, using a BioTek Synergy H1 plate reader. The RLuc activity was normalized to FLuc activity (RLuc/FLuc), and the relative translation activity (RTA) was expresses as relative to the control condition of each experiment.

For the dual luciferases Polio Virus IRES control experiments, 6×10^4^ NIH3T3 cell/well were seeded in 24-well plates and co-transfected with 300 ng of dl PV IRES and 0.5, 1, 2, 4 or 8 ng of *in vitro* transcribed FMDV L protease mRNA. Twenty-four h post-transfection with 100 μl Passive Lysis Buffer and the Firefly and Renilla activities were measured as described above.

To determine the 5’cap requirement for DeRepRLuc and DeRepSRLuc translation, 6×10^4^ NIH3T3 cell/well were seeded in 24-well plates and co-transfected with 500 ng of pDeRep-RLuc and 0.5, 1, 2, 4 or 8 ng of *in vitro* transcribed FMDV L protease mRNA. Twenty-four h post-transfection, cells were lysed with 100 μl Passive Lysis Buffer, 40 µL of cell lysate were mixed with 20 µL Stop & Glo reagent and Renilla luminescence was measured.

### Minute Virus of Mice Infection Assays

MVM was produced by transfecting HEK293T cells with the infectious clone pdBMVp. Viral supernatants were collected after 5 days, filtered through 0.2 µm filter, and the virus was aliquoted, stored at −80 °C and titrated. Viral titration was performed by infecting NIH3T3 cells (1× 10^4^ cells/well) seeded in 24-well plates. Twenty-four hours later, cells were infected with two-fold serial dilutions of MVM in triplicate for 5 h. The media was replaced, and cells were incubated in DMEM with 10% FBS for five days. Cells were fixed with 10% formaldehyde for 1 h at room temperature, followed by crystal violet staining, SDS solubilization and absorbance measurement at 590 nm. Cell survival was calculated as a percentage of the non-infected controls (100%). To assess the antiviral activity of DeRep proteins, the stable NIH3T3 cell were infected as describe above with seven two-fold dilutions of MVM, with dilution 1 as the neat volume where 20% of the cells survive in the titration assay.

### Statistical analysis

Graph generation and statistical analyses were performed using GraphPad Prism version 11.1.0. Data are presented as mean ± SEM or SD from at least three independent experiments. An ordinary one-way ANOVA against the control condition of each experiment was performed, for multiple comparisons ordinary two-way ANOVA was used. Differences were considered statistically significant when p< 0.05.

## RESULTS

### The EPV-derived proteins DeRep and DeRepS are expressed from the same mRNA

We previously described that in *Octodon degus* the intact *EPV-Dependo.43-ODegus* locus is a transcriptionally active gene that is expressed as the protein DeRep of 508 amino acids. Using a western blot assay of degu tissues with two specific antibodies raised against DeRep, we observed a band of the expected migration (∼58 kDa) and, in some samples, a second band around 25 kDa [25]. Because we observed higher expression of both bands in the liver, we compared the pattern of recognition of both antibodies (α-DeRep120 and α-DeRep121) in the liver of three animals and obtained the same pattern previously reported: a band corresponding to DeRep around 58 kDa and a band avobe 25kDa (Figure 1A). This suggested that two different proteins are detected by αDeRep antibodies. Thus, we analysed the DeRep open reading frame (ORF) *in silico* with ATGpr [47].

**Figure 1.**
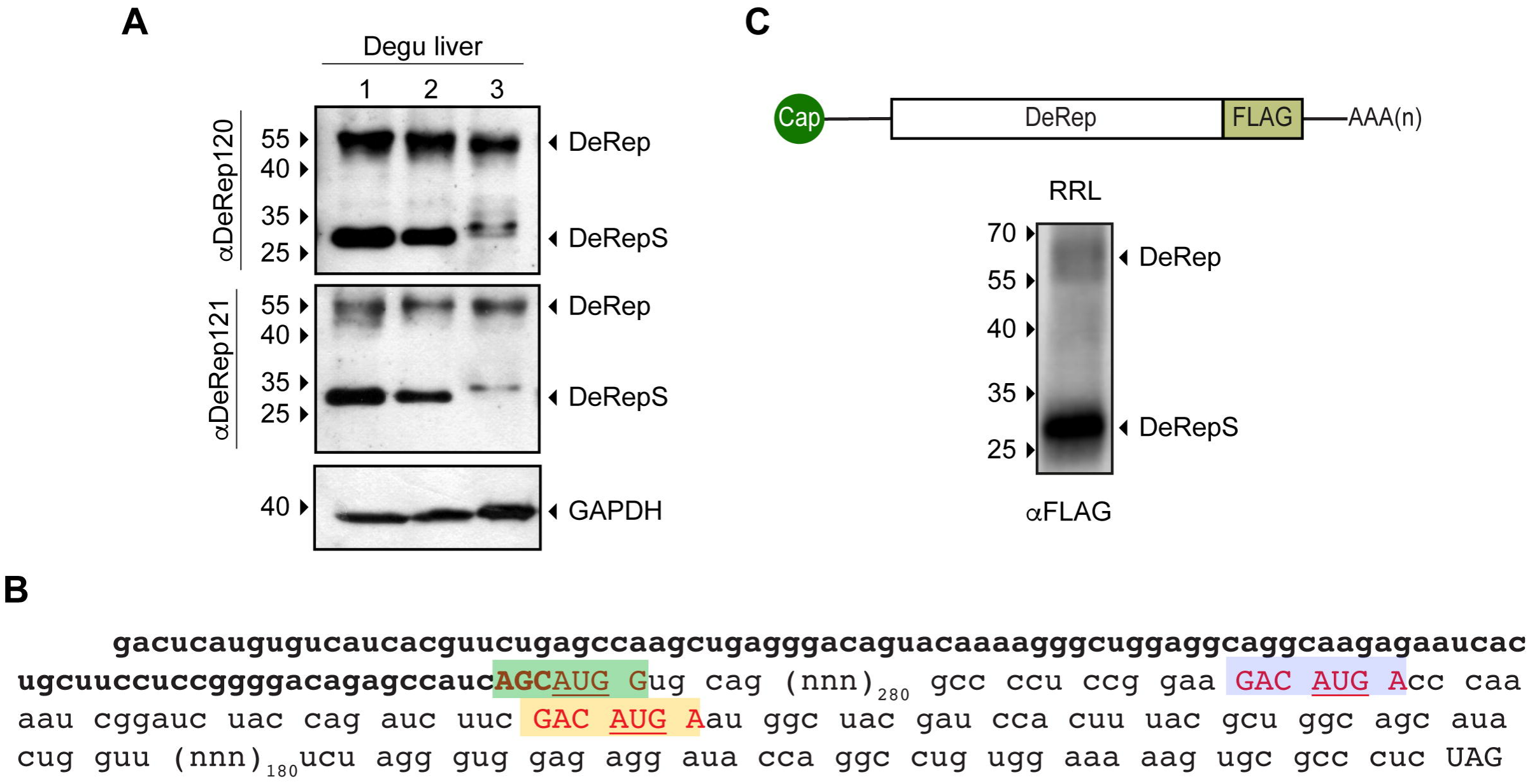
The *EPV-Dependo.43-Odegus* mRNA encodes two proteins, DeRep and DeRepS. **A.** Western blot with αDeRep antibodies of livers obtained from three degus (upper and middle panels). GAPDH was used as loading control (lower panel). The αDeRep antibody used and the migration of the protein marker are shown on the left-hand side. The migration of DeRep, the putative DeRepS and GAPDH are indicated on the right hand-side. **B.** The sequence of the 5’UTR and coding sequence of the *EPV-Dependo.43-Odegus* mRNA is shown. The 5’UTR is depicted in bold letters, The color boxes mark the main AUG in green, AUGS1 in blue and AUGS2 in yellow, their Kozak context is depicted in red letter. For better visualization of the depicted sequences, (nnn) represent the codons that are not shown. **C.** *In vitro* transcription and translation of an mRNA containing the native 5’UTR and DeRep coding sequence fused to a C-terminal FLAG tag. A cartoon of the mRNA is shown above. A western blot with αFLAG antibody is shown below. The protein marker migration is shown on the left-hand side. The migration of DeRep, the putative DeRepS are indicated on the right hand-side.

This program showed that the first ATG (Figure 1B, depicted in green) is in a consensus Kozak context compared to the Kozak rule A/GXXAUGG, and its translation would produce a 508 amino acids protein (DeRep) with a reliability of 0.65 for it to be the initiation codon. The program also showed two internal AUGs (named AUG-S1 and AUG-S2) in the same reading frame as the DeRep initiation codon that could account for the smaller band that we observed. Besides AUG-S1 and AUG-2, manual analysis of DeRep coding sequence, complemented with ATGpr and TISpredictor [48] found 10 other AUGs in frame (Supplementary Figure 1) with different potential to be start codons (Supplementary Figure 2). Translation initiation at AUG-S1 (Figure 1B, depicted in blue) could produce a protein of 220 amino acids, while translation initiation at AUG-S2 (Figure 1B, depicted in yellow) could produce a 209 amino acid protein. Therefore, a smaller protein (DeRepS) could potentially be synthesised in the same frame as DeRep.

The *EPV-Dependo.43-ODegus* locus is derived from the replicase gene of a dependoparvovirus [19]. In the context of an exogenous parvovirus, several replicases can be expressed in the same reading frame by either splicing or the use of alternative promoters [49]. Because *EPV-Dependo.43-ODegus* derived from a single gene, not by the insertion of an ancient parvoviral genome, we hypothesize that DeRep and the putative protein DeRepS are products of the same mRNA and not two different mRNAs or splicing. To test this, we first identified by RACE the 5’untranslated region (5’UTR) of the DeRep coding mRNA, this sequence of 102 nucleotides is shown in Figure 1B in bold letters. We then generate an *in vitro* transcribed mRNA construct encompassing a 5’ cap structure, the 5’UTR, the DeRep coding sequence fused to a C-terminal FLAG tag, and a poly(A) tail. This transcript was translated *in vitro* in a cell-free Rabbit Reticulocyte Lysate (RRL) system. Upon western blot with the α-FLAG antibody, we observed two bands migrating just above 55 kDa and 25 kDa, respectively (Figure 1C). This shows that a single DeRep mRNA transcript carrying its native 5’UTR could direct the synthesis of both protein products, DeRep and DeRepS. Despite the presence of other 10 in frame AUGs with potential to act as start codons inside DeRep coding sequence (Supplementary Figure 1 and 2), the tissue analysis and *in vitro* translation experiment strongly suggest that they do not act as start codons. Therefore, there must be a translational control mechanism regulating the expression of DeRep and its isoform DeRepS.

**Figure 2.**
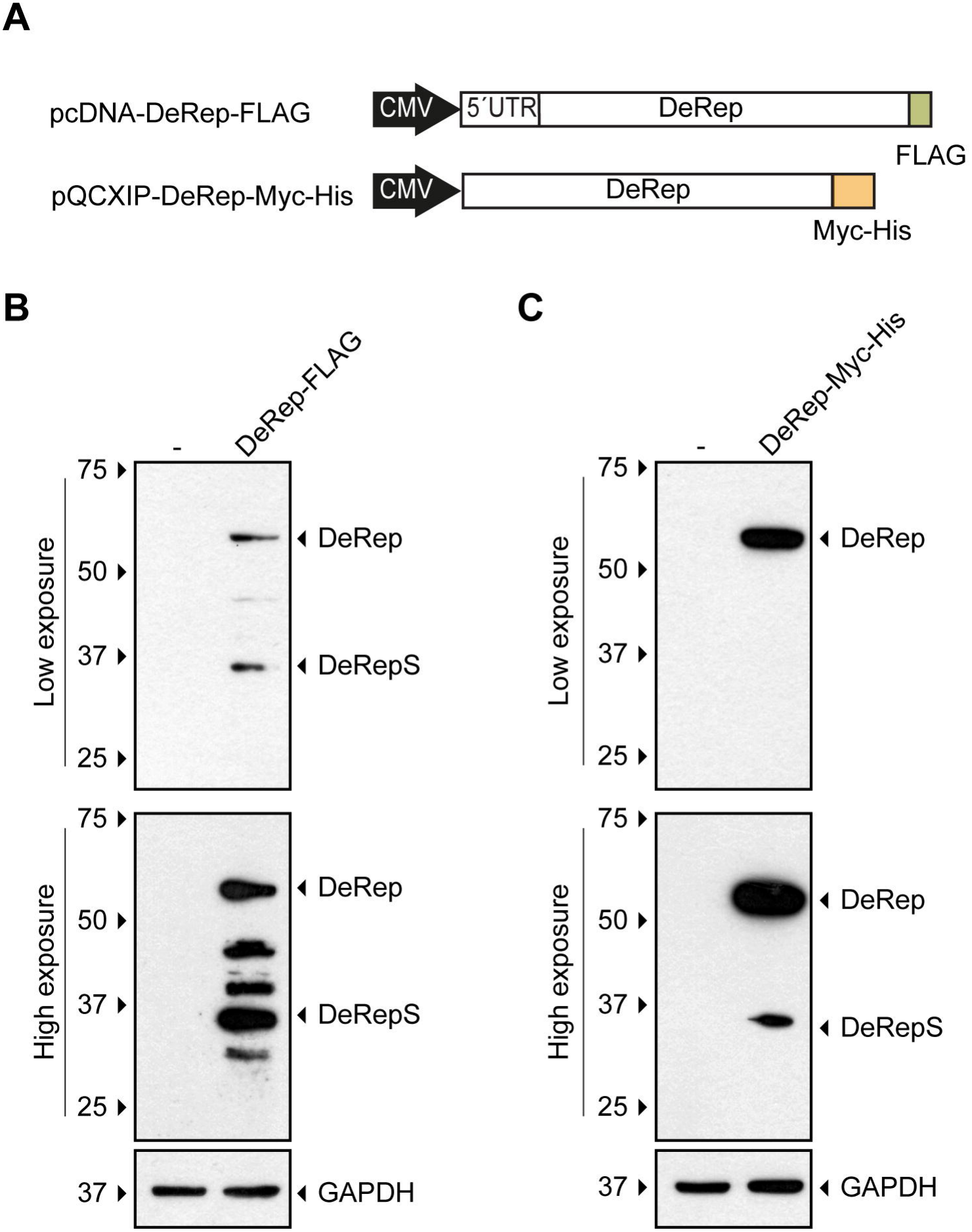
The EPV-derived proteins DeRep and DeRepS are expressed from the same mRNA. **A.** Cartoon of the two constructs used to transfect HEK293T cells. **B**. Extracts from cells transfected with pcDNA-DeRep-FLAG used for western blot with αFLAG antibody. **C**. Extracts from cells transfected with pQCXIP-DeRep-Myc-His were used for western blot with αMyc-tag. GAPDH was used as loading control (lower panel). The exposure used and the migration of the protein marker are shown on the left-hand side. The migration of DeRep, DeRepS and GAPDH are indicated on the right hand-side.

To confirm that DeRep and DeRepS are expressed from the same mRNA, we constructed two plasmids in which DeRep coding sequence is fused to C-terminal tags (Figure 2A). While both have a CMV promoter, the first one includes the native 5’UTR and DeRep fused to a FLAG tag (pcDNA-DeRep-FLAG), and the second one only includes only the native Kozak context of DeRep, fused to a Myc-His tag (pQCXIP-DeRep-Myc-His). Western blot analysis of HEK 293T cells transfected with either plasmid for 48 h, shows that when the construct with the full mRNA (5’UTR and ORF) is used, the αFLAG antibody can detect both proteins with a similar intensity al low (2 min) and high (15 min) film exposure (Figure 2B). When the plasmid carrying only DeRep coding sequence in its Kozak context is used, the αMyc-tag antibody also detect both proteins, but only after high exposure (Figure 2 C). These results confirm that both proteins are synthesized from the same mRNA and suggest that the native 5’UTR is relevant for DeRepS expression.

Finally, to confirm that both proteins are encoded in the same frame and no protein is expressed in the other two reading frames, we engineered reporter constructs controlled by the SV40 promoter in which the DeRep coding sequence and its endogenous 5’UTR were fused in frame and with 1 or 2 extra nucleotides to a Renilla luciferase (RLuc) gene at the C-terminus of DeRep (Figure 3A). The luciferase reporter activity was only detected when the in-frame construct was transfected (Figure 3B), confirming that DeRep and DeRepS are translated in the same reading frame and that no other protein is translated from the *EPV-Dependo.43-Odegus* mRNA.

**Figure 3.**
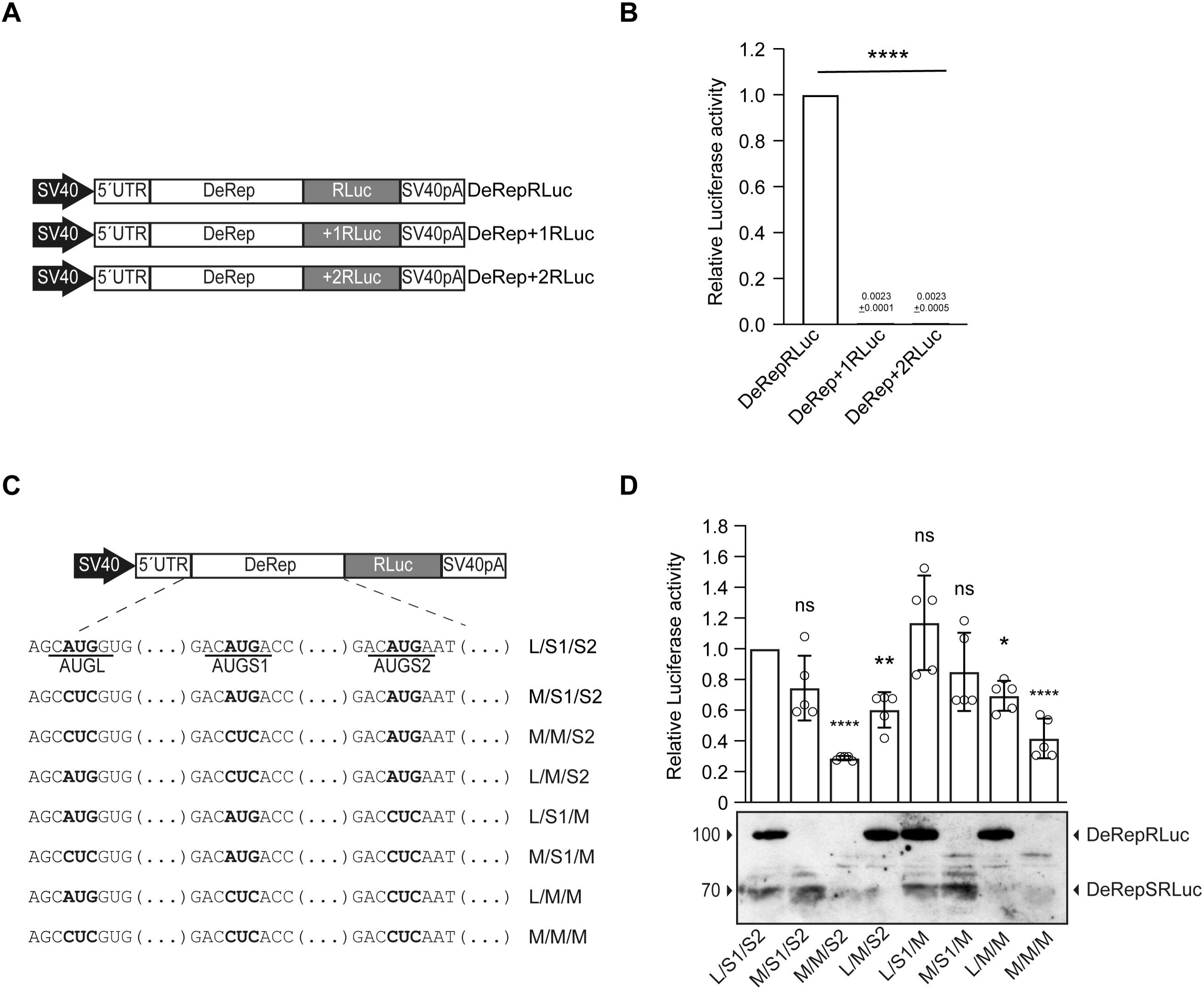
Translation of DeRepS initiates at AUGS1. A and **B.** Protein translation from *EPV-Dependo.43-Odegus* mRNA occurs only in 1 frame. **A.** Cartoon of pDeRepRluc constructs, +1 and +2 indicate the addition of one or two nucleotides between DeRep and Rluc coding sequences. **B.** Protein expression of the constructs shown in A was evaluated in NIH3T3 cells by reporter luciferase activity upon transfection and is express as relative to the in frame DeRepRLuc protein. The average of three independent experiments performed in duplicate is shown. **** p<0.0001. **C.** Cartoon showing the pDeRepRluc construct and depicting AUG-L, AUG-S1 and AUG-S2 or their variants. **D.** The protein expression of the constructs shown in A was evaluated upon transfection of NIH3T3 cells by the reporter luciferase activity and by western blot with αDeRep121. The reporter activity relative to the wild-type construct in five independent experiments performed in triplicate is shown. Error bars are mean ±SD. ns, no significant; * p<0.05; ** p<0.005; **** p<0.00001. One representative western blot is shown. The migration of the protein marker is shown on the left-hand side. The migration of DeRepRLuc and DeRepSRLuc is indicated on the right hand-side. The DeRepRLuc version analysed in each lane are indicated at the bottom.

### DeRepS initiates translation in AUG-S1 by a cap-dependent mechanism

To map the exact translation initiation site of DeRepS we selectively mutated the initiation codon of DeRep (AUG-L) and the putative initiation codons of DeRepS (AUG-S1 and AUG-S2) to CUC to disrupt their capacity to initiate translation, either individually or in combination, in the context of pDeRepRLuc (Figure 3C). The expression of these mutant constructs was evaluated in NIH3T3 cells through the luciferase reporter gene activity and by western blot with the α-DeRep121 antibody to detect the corresponding fusion proteins DeRepRLuc (∼100 kDa) and DeRepSRLuc (∼70 kDa). The wild-type construct showed the highest reporter activity, and both proteins were detected by western blot (Figure 3D, L/S1/S2). When the primary start codon (AUG-L) was mutated individually, we observed a non-significant reduction on luciferase activity compared to that of the wild-type construct, and the western blot revealed that this single mutation prevented the expression of DeRepRLuc, while conserving the expression of DeRepSRLuc (Figure 3D, M/S1/S2), suggesting that the remaining functional start codons compensate for the loss of AUG-L. The double mutation of AUG-L and AUG-S1 showed a significant reduction in luciferase activity to 28%, and neither DeRepRLuc nor DeRepSRLuc was detected by western blot (Figure 3D, M/M/S2). When AUG-S1 was mutated individually, a significant reduction of the luciferase activity to 60% compared to the wild-type construct was observed, and the western blot only showed the expression of DeRepRLuc (Figure 3D, L/M/S2), suggesting that AUG-S1 could be the initiation codon of DeRepS. Mutation of AUG-S2 did not affect the reporter signal or prevented the synthesis of the DeRepSRLuc, since both proteins were detected by western blot (Figure 3D, L/S1/M), supporting AUG-S1 as DeRep initiation codon. On the other hand, the simultaneous mutation of AUG-L and AUG-S2 resulted in luciferase activity similar to that of the wild-type construct, and only DeRepSRLuc was detected by western blot (Figure 3D, M/S1/M). As with the single AUG-S1 mutation, simultaneous mutation of both internal AUGs showed a 60% reduction in luciferase activity compared to the wild-type, and only DeRepRLuc was detected by western blot (Figure 3D, L/M/M). Finally, the triple mutant behaved like the AUGL/AUGS1 double mutant, with a significant reduction of the reporter activity to and no expression of either protein (Figure 3D, M/M/M). Together, these findings establish that AUG-S1 is the star codon of DeRepS, and that AUG-S1 significantly contributes to *EPV-Dependo.43-Odegus* mRNA translation.

Given that the expression of DeRep and DeRepS occurs from the same mRNA, and both proteins can be detected in the animal tissues (Figure 1A) as well as in cells transfected with the C-terminal fusions (Figures 2 and 3D), we thought it is possible that translation initiates in a canonical cap-dependent manner for DeRep, and by an Internal Ribosomal Entry Site (IRES) for DeRepS. To analyse this, we made use of the Foot-and-Mouth Disease Virus (FMDV) L protease, which cleaves the host eukaryotic initiation factor 4G (eIF4G), impairing the interaction of eIF4E-eIFG and thus, the cap-dependent translation [50] and allowing most IRES-dependent as well as non-canonical eIF3d dependent translation to occur [50–53]. If translation is initiated by both mechanisms, co-expression of FMDV L protease along with pDeRepRLuc should affect reporter activity, similar to the AUG-L mutant, while maintaining DeRepSRLuc and thus the reporter activity to a steady level with increasing protease doses. We observed that the co-transfection of pDeRepRLuc reporter plasmid with increasing amounts of the FMDV L protease mRNA resulted in a significant dose-dependent reduction in the reporter activity (Figure 4A), suggesting that both proteins initiate translation in a canonical cap and eIF4G-dependent manner.

**Figure 4.**
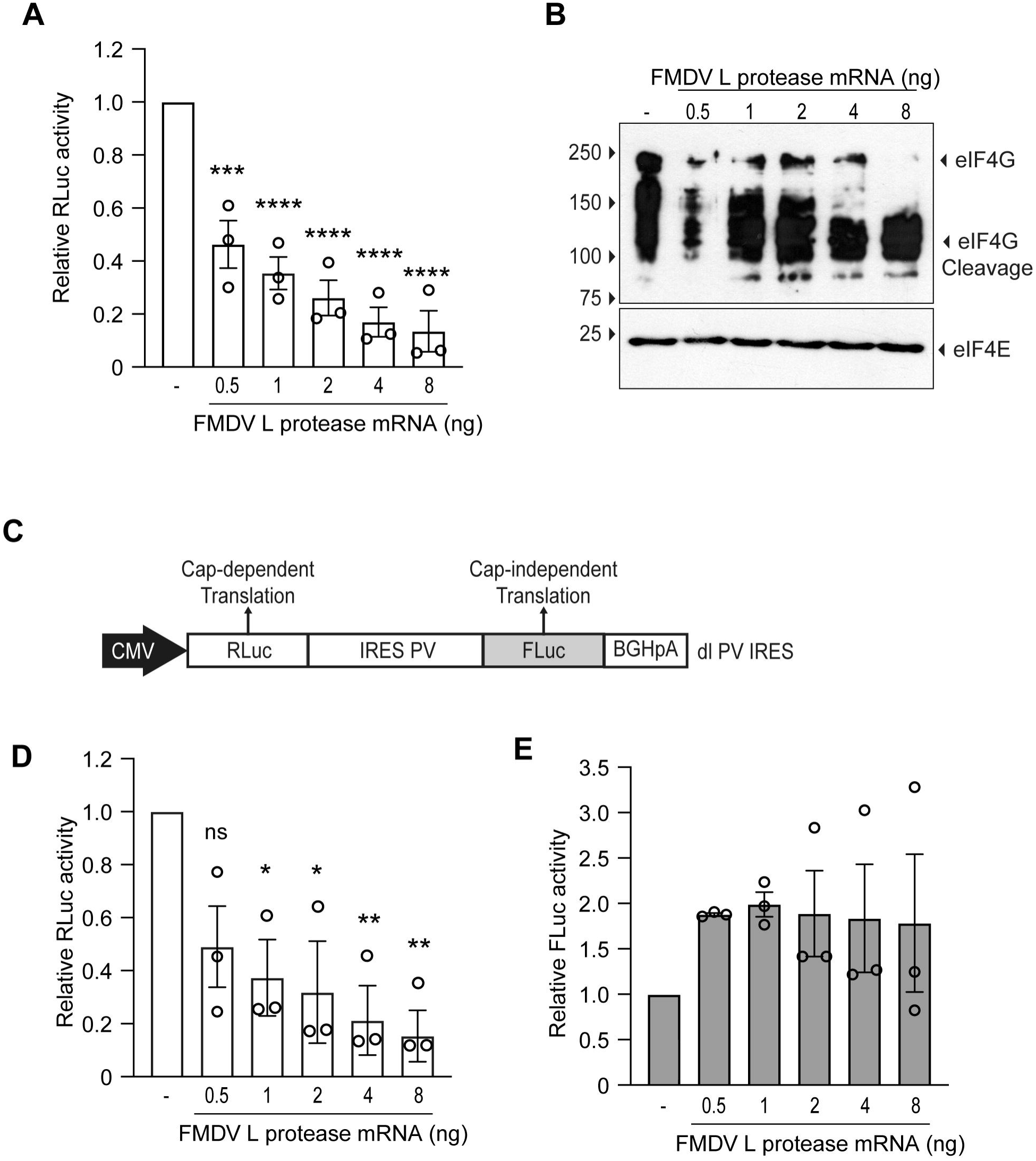
Translation of the *EPV-Dependo.43-Odegus* mRNA occurs only in a Cap-dependent manner. NIH3T3 cells were transfected with pDeRepRluc or pdl PV IRES or co-transfected with pDeRepRluc or pdl PV IRES and increasing doses of the *in vitro* transcribed mRNA of FMDV L protease. **A.** The luciferase reporter activity of pDeRepRluc was measured and expressed as relative to the control without L protease. **B.** Representative western blot of the cell lysates from A with αeIF4G and αeIF4E antibodies. The migration of the protein marker is shown in the left-hand side. The migration of intact and cleaved eIF4G as well as the eIF4E control are indicated on the right hand-side. The condition on each lane is indicated on the top. **C.** Cartoon showing the pdl PV IRES construct. **D**. The luciferase reporter activity of the Cap-dependent Rluc cistron, expressed as relative to the control without L protease, is shown. **E.** The luciferase reporter activity of the IRES-dependent Fluc cistron, expressed relative to the control without L protease, is shown. For A, D and E the average of three independent experiments performed in duplicate is shown. Error bars are mean ±SEM; ns, no significant; * p<0.05; ** p<0.01; *** p<0.001; **** p<0.0001.

The activity of the L protease was confirmed by the specific cleavage of eIF4G by western blot (Figure 4B) and by using a dual luciferase poliovirus IRES plasmid (dl PV IRES), a bicistronic dual-luciferase reporter containing a cap-dependent (RLuc) and an IRES-dependent (FLuc) cistron (Figure 4C) in each of the three experiments. In this control, FMDV L protease expression significantly reduced the cap-dependent translation of RLuc (Figure 4D) while leaving the poliovirus IRES-dependent translation of FLuc stimulated (Figure 4E).

### The 5’UTR length controls the expression of DeRep and DeRepS

Having shown that DeRepS is synthesized from AUG-S1 in a strictly cap-dependent manner, we asked if the length of the 5’UTR of DeRep mRNA had any influence on the translation of these two proteins. Unlike most mammalian mRNAs that have an average 5’UTR of 150-200 nucleotides [54], we found that DeRep mRNA’s 5’UTR only have 102 nucleotides (Figure 1B). We also found that the 5’UTR encodes an out of frame upstream ORF (uORF) of 37 amino acids (Supplementary figure 1), with a start codon at nucleotide six in a weak Kozak context (Supplementary figure 2). This relatively short sequence and the presence of an uORF with an even shorter 5’UTR (6 nucleotides) suggested to us that DeRepS translation initiation could be mediated by a specialized translation mechanism, such as leaky scanning, translation-reinitiation or ribosome shunting.

Leaky scanning is the process by which scanning ribosomes skips the suboptimal first initiation codon and initiate at a downstream site [39]. Leaky scanning efficiency is highly sensitive to 5’UTR length, shorter sequence facilitates bypassing of the primary start codon, even when it has an optimal Kozak context, allowing initiation from internal codons [35, 41, 42, 55]. To test if the length of the 5’UTR of DeRep mRNA influences the translation of each protein, we engineered a panel of *in vitro* transcribed mRNA constructs featuring 5’UTRs of different lengths upstream of the primary AUG-L (Figure 5A), which were subject to *in vitro* translation in RRL. The constructs considered the wild-type 5’UTR, a shorter 5’UTR with the 50 nucleotides of the sequence upstream of AUG-L and no uORF, or extensions of the wild-type 5’UTR to the genomic contexts up to 200 or 300 nucleotides from AUG-L. Western blot analysis of the translation products showed a clear 5’UTR length-dependent modulation of protein expression (Figure 5B). Progressively extending the length of the 5’UTR length enhanced DeRep translation while suppressing the expression of DeRepS. This shows that the 102 nucleotides 5’UTR of the DeRep mRNA is a critical determinant that allows a fraction of scanning ribosomes to bypass the primary start codon and initiate translation at AUG-S1.

**Figure 5.**
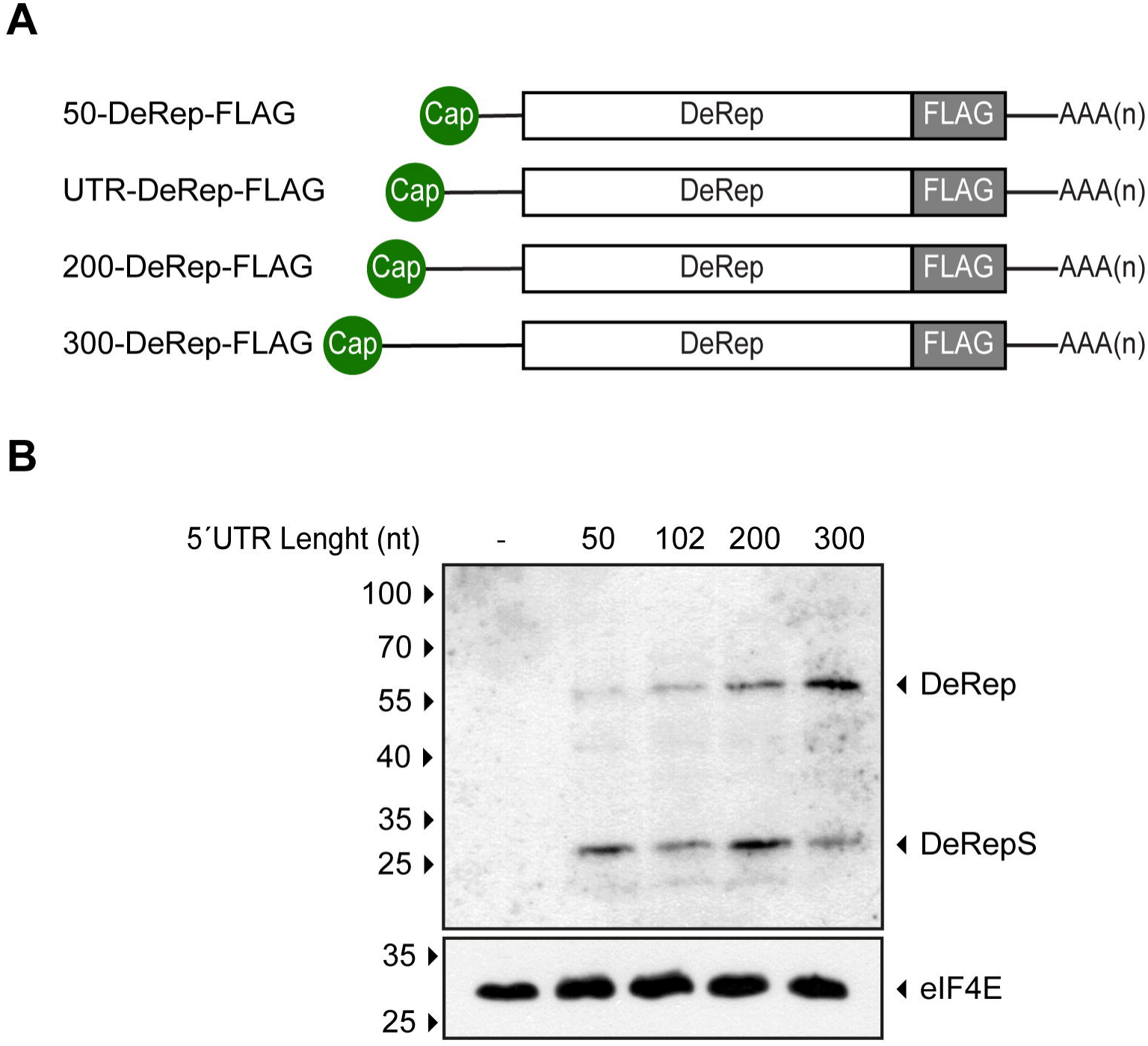
Decreasing 5’UTR length increases the expression of DeRepS. **A.** Cartoon showing the *in vitro*-transcribed mRNA design to evaluate the effect of 5’UTR length over the on translation of DeRep and DeRepS. Each mRNA features the 5’cap structure, a 5’UTR of varying length, the DeRep coding sequence fused to a C-terminal FLAG tag, and a Poly(A) tail. **B.** Representative αFLAG western blot showing the protein expression profiles of the mRNA depicted in A after *in vitro* translation. eIF4E detection in the RRL was used as a loading control. The migration of the protein marker migration is shown on the left-hand side. The migration of DeRep, DeRepS and eIF4E are indicated on the right hand-side. The length of each mRNA template is shown above the gel.

### DeRep and DeRepS independently confer cellular protection against MVM infection

We have previously shown that DeRep expression in mice cells confer protection against the cytolytic protoparvovirus MVM, by directly binding to the viral genome [25]. DeRepS correspond to the last 220 amino acids of DeRep, conserves the helicase domain of the viral replicases, as well as the nuclear localization signal, but lacks the DNA binding domain (Figure 6A). Because we showed the antiviral effect using a version of DeRep with a 3xFLAG tag at the N-terminal, we were not sure if that construct was able to express DeRepS or not. Thus, we generated a mutant version unable to express DeRepS named DeRepΔS, as well as DeRepS in the same context of our original construct. Upon generation of stable NIH3T3 cell we detected the presence of each protein at the expected size with αDeRep121 and αFLAG antibodies (Figure 6B). To our surprise, our original construct expressed only the full-length protein. This last observation and the fact that we previously found DeRep associated with the viral DNA [25], led us to hypothesize that the antiviral activity was restricted to DeRep.

**Figure 6.**
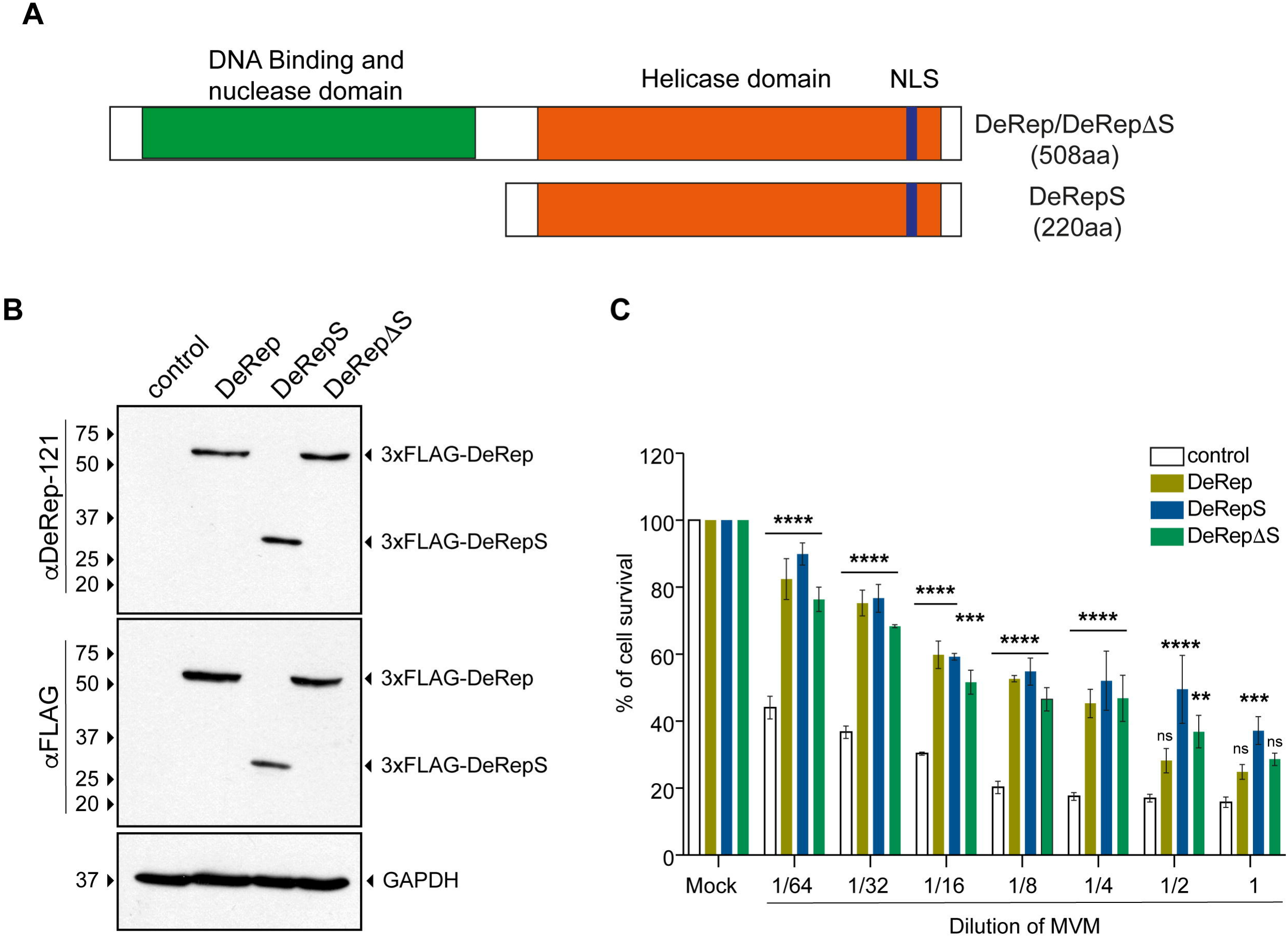
The proteins expressed from the EPV locus *EPV-Dependo.43-Odegus* DeRep and DeRepS individually confer protection from MVM infection. **A.** Schematic representation of DeRep and DeRepS proteins and their domains. **B and C**. NIH3T3 cells stably expressing 3xFLAG-DeRep, 3xFLAG-DeRepS, 3xFLAG-DeRepΔS or an empty vector (control) was generated and then infected with different dilutions of MVM. B. Representative western blot showing the expression of 3xFLAG-tagged proteins using αDeRep 121 or αFLAG antibodies; GAPDH was used as a loading control. The molecular weight markers are indicated on the left-hand side. The migration of 3xFLAG-DeRep, 3xFLAG-DeRepS and GAPDH is indicated on the right-hand side. **C**. Infectivity of MVM in control (white bars), 3xFLAG-DeRep (light green bars), 3xFLAG-DeRepS (blue bars) and 3xFLAG-DeRepΔS (dark green bars) expressing cells. The average of three independent experiments, each one performed in triplicate, is shown. Results are expressed as a percent of surviving cells, with 100% representing non-infected cells. Error bars are mean ± SEM. An ordinary two-way ANOVA against the control cell line was performed; ns,non-significant; ** p=0.0017; *** p=0.0007; and **** p<0.0001.

To assess whether DeRepS could confer protection from MVM infection, we infected the stable cell lines with different doses of MVM. As expected, both full-length proteins protected NIH3T3 cells from MVM infection compared to the control cells (Figure 6C). Unexpectedly, DeRepS protected the cells from MVM infection at the same doses as the full-length protein, and it also protected the at the highest concentrations of the virus (Figure 6C, blue bars). These results indicate that both proteins retain independent functional activity and can restricting MVM replication individually.

## DISCUSSION

In this study, we investigated the translational mechanisms governing expression of the *EPV-Dependo.43-ODegus* locus, an EPV derived from an intact dependoparvoviral *rep* gene present in the genome of the *Octodon degus* rodent. Using complementary *in vitro* and *ex vivo* approaches, we demonstrate that two proteins, DeRep and DeRepS, are synthesized from the same mRNA and independently have antiviral activity. Furthermore, our results show that both proteins are translated in a cap-dependent manner from the same mRNA and that DeRepS synthesis is regulated at the translational level by an alternative translation initiation mechanism influenced by the length of the 5′ UTR of DeRep mRNA. These findings provide evidence that an endogenized viral gene can utilize alternative translation initiation to expand its proteomic diversity.

In extant parvoviruses-the ancestral lineage of the *EPV-Dependo.43-ODegus* locus, the protein diversity is achieved using alternative promoters and alternative splicing events [27, 56]. For example, in the dependoparvirus AAV2, one of the closest “living” relatives of this EPV [19], the P5 promoter controls the transcription of an mRNA that unspliced encodes Rep78 and after splicing encodes Rep68, while the P19 promoter controls the transcription of a smaller mRNA that unspliced encodes Rep52 and upon splicing encodes Rep40 [33, 57]. Dependoparvoviruses indeed use alternative translation initiation, such as leaky scanning; however, it is restricted to the structural *cap* gene. Their transcription is controlled by the p40 promoter, and transcript will undergo alternative splicing to produce two mRNAs, one to synthesize VP1 and the second one to synthesize VP2 and, by leaky scanning, VP3 [28]. These strategies allow the expression of several Rep and VP proteins that differ at their N-terminus. Our findings reveal a possible host adaptation to produce proteins that differ at their N-terminus: following germline integration, the endogenized *Rep* gene co-opted an alternative translation initiation mechanism to regulate its proteomic output, revealing an additional layer of functional complexity in the domestication of viral genetic elements. Although, it is also possible that host conserved the translation mechanism of this ancestral *Rep* gene, and that dependoparvoviruses have evolved to control Rep proteins expression trough different promoter and alternative splicing.

In the scanning model, 40S ribosomal subunit binds close to the 5’cap and scan linearly until they encounter the first AUG. However, in some circumstances a significant proportion of scanning ribosomes fail to initiate at the first AUG codon but instead continue scanning until they reach and alternative initiation codon downstream [39, 58]. Because ribosomal entry is strictly 5’-end-dependent, eukaryotic mRNA are predominantly monocistronic [39]. However, both cellular organisms and viruses bypass the “first-AUG rule” to express multiple proteins or isoforms from a single mRNA [35, 39–42]. Ribosomal leaky scanning has emerged as a widespread, tunable regulatory mechanism to skip the first AUG across viral, fungal, algal, plant and mammalian genomes [39, 59–61]. Here, instead of stopping at the first (5’-proximal) AUG, the ribosome can miss it and simply “drive” through to initiate translation at a downstream start codon. Whether the ribosome skips an AUG depends heavily on the nucleotide surrounding it. Purines at −3 and +4 create a “strong” Kozak context, ensuring efficient recognition, while pyrimidines at these positions create a “weak” context, reducing recognition efficiency and triggering leaky scanning. The length of the 5’UTR and the cap proximity are also a determinant, where excessively short 5’UTR create a cap-proximal “blind spot” that allow the ribosome to skip even a strong Kozak AUG [39, 55, 58, 62, 63]. The presence of an uORF with a weak Kozak context and with a 5’UTR of only 6 nucleotides in DeRep mRNA suggest that the first AUG is skipped by leaky scanning and that the ribosome continue scanning until reaching AUG-L, to initiate DeRep synthesis (Figure 7B).

**Figure 7.**
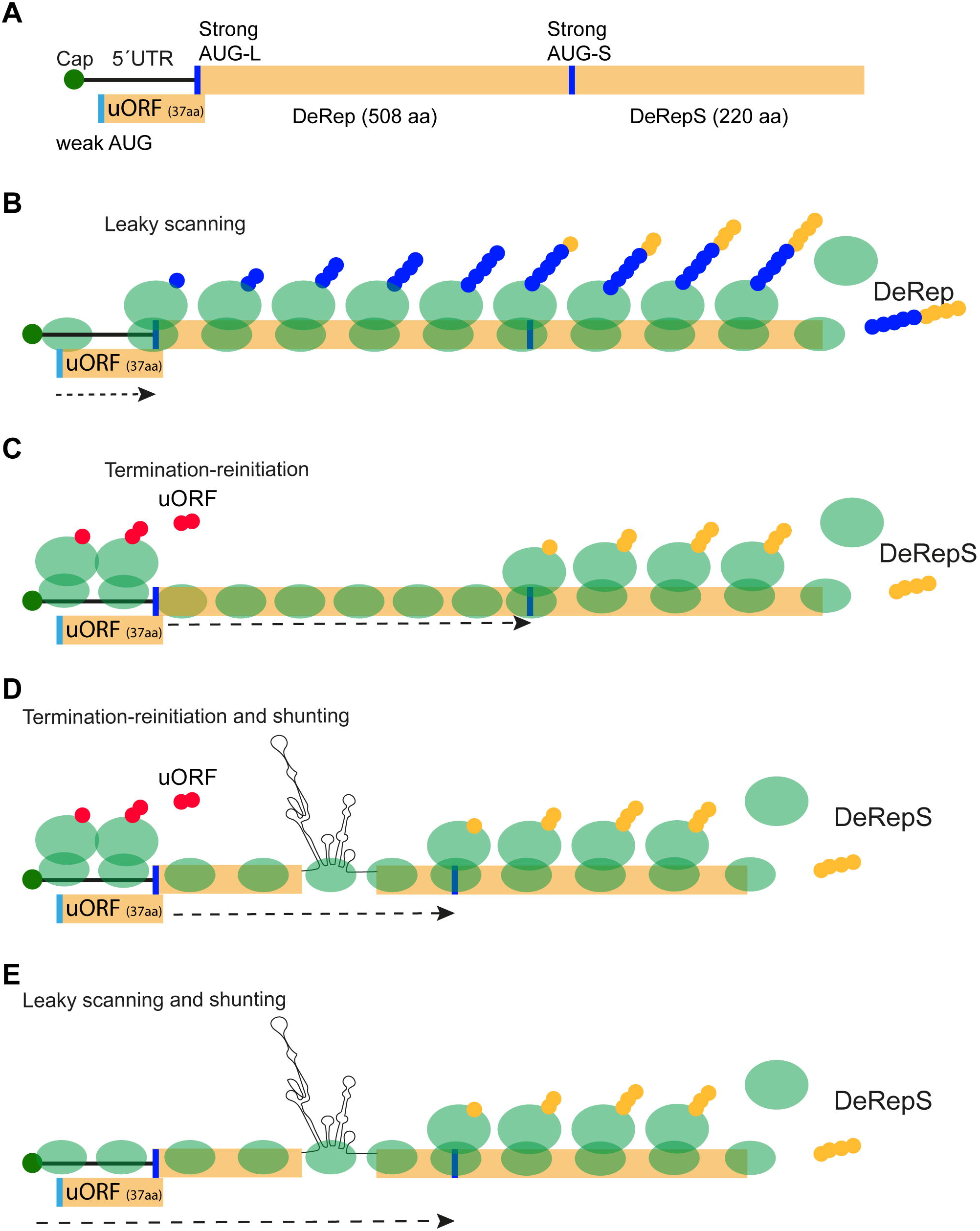
Proposed mechanism for the expression of DeRep and DeRepS from the same mRNA. **A.** Schematic representation of the *EPV-Dependo.43-ODegus* mRNA, the 5’cap, the 106 nucleotide 5’UTR (black line) and the uORF of 37 amino acids and its start codon with a weak Kozak context (light blue) are depicted. The main ORF is depicted as an orange rectangle, the strong start codon of DeRep (508 amino acids) and DeRepS (220 amino acids) are depicted in blue. **B.** DeRep translation might initiates after leaky scanning of the uORF. The doted arrow represents the scanning of the ribosome along the mRNA. **C.** After uORF translation and termination, the ribosome 40S ribosomal subunit might continue scanning linearly until AUG-S1 is found, and DeRepS translation initiates. **D.** After uORF translation and termination, the ribosome 40S ribosomal subunit might continue scanning and shunt along a secondary structure until AUG-S1 is found, and DeRepS translation initiates. **E.** It is also possible that the scanning ribosome misses uORF and AUG-L by leaky scanning in a linear manner and then shunt along a secondary structure until AUG-S1 is found, and DeRepS translation initiates.

One alternative, for the observation that a protein of a smaller size than DeRep is detected in western blot assays when antibodies against DeRep or a C-terminal tag are used, is self or proteolytical cleavage. We discard this because in the context of DeRepRLuc, the mutation of AUG-L allows the expression of a protein of the expected size for DeRepSRLuc when the full-length protein is absent; and in the context of the mutant DeRepΔS only the full-length protein can be detected by western blot with the specific DeRep antibody. Our results by *in vitro* transcription and translation (Figure 1C), as well as with the plasmids with C-terminal tags (Figure 2 and 3) strongly suggest a dual synthesis of DeRep and DeRepS from a single transcript driven by alternative cap-dependent translation initiation mechanisms, rather than a post or co-translational processing.

DeRepS translation initiation occurs at AUG-S1 site. This was determined by mutating the putative start codons that could initiate translation of a peptide of the expected size in the context of the plasmid pDeRepRLuc (Figure 3A), that contains the native 5’UTR of the *EPV-Dependo.43-ODegus* mRNA. In this context, all the constructs were AUG-S1 was mutated to CUC showed a significant reduction on luciferase activity relative to the wild-type protein, as well as the absence of the ∼70kDa band in the western blot, while mutation of AUG-S2 showed full luciferase activity and the two bands in the western blot (Figure 4D). We expected that the simultaneous ablation of both AUG-L and AUG-S1 abolished translation, but we observed between 28% (M/M/S2) and 35% (M/M/M) of the reporter activity of the control when both were mutated. As sequence analysis reveals 10 other potential alternative start codons in frame, within weak and strong Kozak contexts throughout the DeRep transcript (Supplementary figure 1 and 2), we perform the mutation of AUGs 2, 3 and 4, that are located between AUG-L and AUG-S1, in the context of the triple mutant, reaching 17% of luciferase activity (data not shown). This residual luminescence in these mutants likely could reflect cryptic initiation at other AUGs, that could act as start codons in the absence of the two main start codons, AUG-L and AUG-S1.

The expression of different proteins that differ on their N-terminus from a single mRNA can be accounted by different translation initiation mechanisms such as cap-dependent leaky scanning, termination-reinitiation, ribosome shunting or by a cap-independent IRES. Using the pDeRepRLuc construct, that allows the expression of DeRepRLuc and DeRepSRluc (Figure 3D, L/S/S and L/S/M), we showed that translation initiation for both proteins is dependent on the recognition of the 5’cap by eIF4G (Figure 4A). Most IRES do not depend on the presence of intact eIF4G, but it has been described that some specialized IRESs require intact eIF4G and other initiation factors to initiate cap-independent translation [64, 65]. Although, a specialized IRES cannot be out ruled by our experimental set up, especially considering that modelling the first 850 nucleotides of the mRNA (that include the 5’UTR and part of DeRep coding sequence) with RNAfold [66] and RNAStructure (https://rna.urmc.rochester.edu/RNAstructureWeb/), predicted a highly structured region between nucleotides 450-780 (data not shown), the observation that when the tag is at the N-terminus DeRepS cannot be detected with and DeRep antibodies (Figure 6B and [25]), strongly suggest that this mRNA does not contains an IRES. The presence of an out of frame uORF in the 5’UTR region with a stop codon overlapping with the initiation codon of DeRep, strongly suggest that termination-reinitiation could lead to the synthesis of DeRepS (Figure 7C). During termination-reinitiation the 40S subunit of the ribosome that translate the short ORF have the capacity to resume scanning and reinitiate on a downstream ORF, but it can take time for such ribosomes to reacquire the relevant initiation factors, and some AUG codons may be bypassed [39, 67, 68]. This could explain why AUGs 2 to 4 are bypassed and translation of DeRepS starts at AUG-S1.

Leaky scanning and termination-reinitiation could only explain the expression of DeRep and DeRepS in the native context or when the native 5’UTR is present and does not account for DeRepS expression from the pQCXIP-DeRep-Myc-His vector (Figure 2C) or when the 5’UTR is shorten to only 50 nucleotides (Figure 5). Thus, it is possible that the highly structured predicted region between nucleotides 451-780 located in the coding region could allow the discontinuous scanning by shunting (Figure 7D). In the context of these two experiments DeRep initiated translation by cap-dependent canonical linear scanning, while DeRepS could start by a combination of leaky scanning that misses AUG-L and non-linear scanning by shunting. Structural studies support a model in which the ribosome engages the 5’end of the mRNA covering 40-50 nucleotides close to the cap [69], where start codons located very close to the 5’cap can be inefficiently recognized or bypassed even if they are in an optimal Kozak context [42] such as the case of AUG-L. According to this, it is possible that the 50 nucleotides 5’UTR mRNA alters ribosomal scanning kinetics as the recruitment of new ribosomes to the 5’cap pushes a fraction of the scanning 40S subunits to bypass the primary start codon (AUG-L). These 40S subunits continue scanning downstream either linearly of by shunting until recognizes the alternative internal start codon AUG-S1, resulting in the translation of DeRepS. This could also explain why the main protein produced by the RRL when the 5’ UTR is only 50 nucleotides is DeRepS. On the other hand, when cells are transfected with pQCXIP-DeRep-Myc-His we observed a higher production of DeRep than DeRepS (Figure 2C). Here it is possible that majority of the scanning ribosomes initiate translation at AUG-L, and a small proportion skip AUG-L influenced by its context. In mammals, optimal start codon recognition depends on the motif GCC(A/G)CCaugC, where the purine a position −3 and G at position +4 serve as the dominant determinants of initiation efficiency [39, 70]. AUG-L has the −3 and +4 requirements to be considered a strong Kozak and therefore should not be passed by scanning ribosomes, specially without the context of its native 5’UTR. But genome-wide 40S translation complex profiling (TCP-seq) in human cells has refined this rule, revealing that cytosine (C) at positions −1 and +5 strongly prevents leaky scanning, at least on ultra-short 5’ UTRs (<30 nt) [62, 63]. The context of AUG-L is AGGaugGUG, lacking those extra determinants that are present in AUG-S1 GACaugACC. This extra determinants of the context could explain why AUG-L is missed during some scanning events (Figure 7E), why AUG-S1 is the starting codon of DeRepS and why in figure 2C we observed DeRepS only after longer film exposure.

The extension of the native 5’UTR up to 200 or 300 nucleotides does not include more AUG, maintaining only the start codon of uORF. Here we observed enhanced translation of DeRep and suppression of DeRepS (Figure 5B), this could be explained by more scanning events bypassing by leaky scanning the weak start codon of uORF, probably due to longer scanning from the 5’end. In this scenario fewer scanning events initiate translation of uORF that will allow termination-reinitiation and possibly shunting or non-linear scanning to start translation of DeRepS at AUG-S1. It is important to underscore that our results cannot fully rule out that other regulatory mechanisms may contribute to the abundance of DeRep and DeRepS, and that it is possible that the mechanism analysed work together to allow the expression of both proteins from the same mRNA.

The domestication of endogenous viral elements (EVEs) frequently involves the exaptation of viral coding sequences to fulfil novel physiological roles within the host, including protection against extant viruses [13–18, 25, 71]. In this study, we demonstrate that the parvovirus-derived EVE *EPV-Dependo.43-ODegus* expressed two functional protein products, DeRep and DeRepS, from a single mRNA transcript (Figure 1 and 2). More importantly, our results show that both proteins can individually restrict MVM replication (Figure 6C). Although DeRepS corresponds to the last 220 amino acids of DeRep, it retains the nuclear localization signal and the helicase domain of parvoviral Rep proteins but lacks the DNA-binding and nuclease domains. We previously demonstrated that DeRep can bind MVM DNA [25]; here we show that DeRepS, which lacks the DNA binding domain and has nuclear localization (data not shown), confers similar or even better protection against MVM infection, indicating that DNA binding is not the only mechanism of DeRep antiviral activity. For other EVEs, it has been shown that they can act as dominant-negative restrictors through direct protein-protein interactions with viral polymerases. For example, the endogenous bornaviral element *itEBLN* in the thirteen-lined ground squirrel restricts the exogenous Borna disease virus 1 (BoDV-1) by interfering with the transport of the viral ribonucleoprotein complex [72]. Parvoviral replication strictly requires the precise oligomerization of non-structural proteins or replicases, such NS1 for MVM, to drive DNA amplification and genome packaging [73, 74]. The observation that DeRepS, that has a 43% of identity to NS1, can restrict MVM replication without the DNA binding domain present in DeRep, suggest that these EPV derived proteins could also act as dominant-negative interfering with the correct assembly of the replication machinery. Further experiments to better understand the mechanism of antiviral activity are required.

While the restriction of MVM shows a clear antiviral activity, the evolutionary persistence of the *EPV-Dependo.43-ODegus* locus raises the question of whether defence against contemporary parvoviral infection is the sole selective pressure driving its genomic maintenance. Given that dependoparvoviral Rep proteins are multifaceted enzymes involved in viral DNA replication, transcription and packaging of viral DNA [30–32, 75], it is plausible that this locus has been exapted to perform intrinsic physiological roles in host DNA metabolism or genomic stability. In this context, the acquisition of an alternative translation initiation, to produce two proteins from the *EPV-Dependo.43-ODegus* mRNA, acquires profound physiological significance. This could allow the host to precisely regulate the intracellular stoichiometry of two distinct isoforms. The differential preservation of these functional domains suggests that these variants could interact with distinct cellular partners or regulatory networks, and function cooperatively in basal cellular physiology.

In summary, our findings show that the dual synthesis of DeRep and DeRepS is a strictly regulated process likely driven by cap-dependent ribosomal leaky scanning (DeRep) coupled with termination-reinitiation and possibly a degree of shunting or non-linear scanning (DeRepS). By exploiting a natively short 5’UTR, the host fine-tunes the probability of ribosomal bypass at the uORF, ensuring the concurrent production of both isoforms from a single mRNA. To our knowledge, this study provides the first evidence of a *rep*-derived endogenous viral element utilizing alternative translation initiation to govern its expression. Ultimately, this reveals a profound new layer of complexity in the domestication of viral genetic elements: the host genome does not merely co-opt the viral coding sequence but actively controls their expression by alternative translation initiation mechanisms to maximize and diversify the EPV proteomic output.

## ACKNOWLEDGEMENTS

We acknowledge Dr. Marcelo Lopez-Lastra for technical help with *in vitro* transcription and translation expereimnts and for sharing plasmids, Drs. Stephen P. Goff and Peter Tattersal for sharing plasmids and Dr. Rodrigo Aguilar for critical discussion of the results.

## AUTHOR CONTRIBUTIONS

LFG, PLA and GA conceptualize the study; LFG, GA, FCB and FJB acquired funding; FJB, RJG and FCB contribute resources for the study; LFG, PLA, AB and GA performed the experiments; PLA and GA did the formal analysis, GA curated the data, PLA and GA visualize and prepare the figures; GA and PLA wrote the original draft. All authors have read and approved the final version.

## DATA AVAILABILITY

The complete data and the analysis performed will be deposited upon acceptance of this manuscript at the institutional repository of Universidad Andrés Bello

---

**Supplementary figure 1. Sequence of the 5’UTR and coding sequence of the *EPV-Dependo.43-Odegus* mRNA.** The amino acid sequence of the uORF encoded in the 5’UTR is depicted in gray, the start codon of uORF is depicted in blue letters. The in frame start codons in DeRep coding sequence are labelled above the AUG, the nucleotides corresponding to the Kozak context are in bold. The amino acid sequence of DeRep is shown below the nucleotide sequence.

**Supplementary figure 2. Summary of ATGpr and TISpredictor analysis.** In the first column the number indicates the AUG from the 5’end and in parenthesis the denomination of each AUG in figure 1.

