## Supplementary figures and images for "DeRep and DeRepS: Two endogenous parvoviral-derived proteins with antiviral activity are encoded in the same mRNA"

### Suplemental figure 1

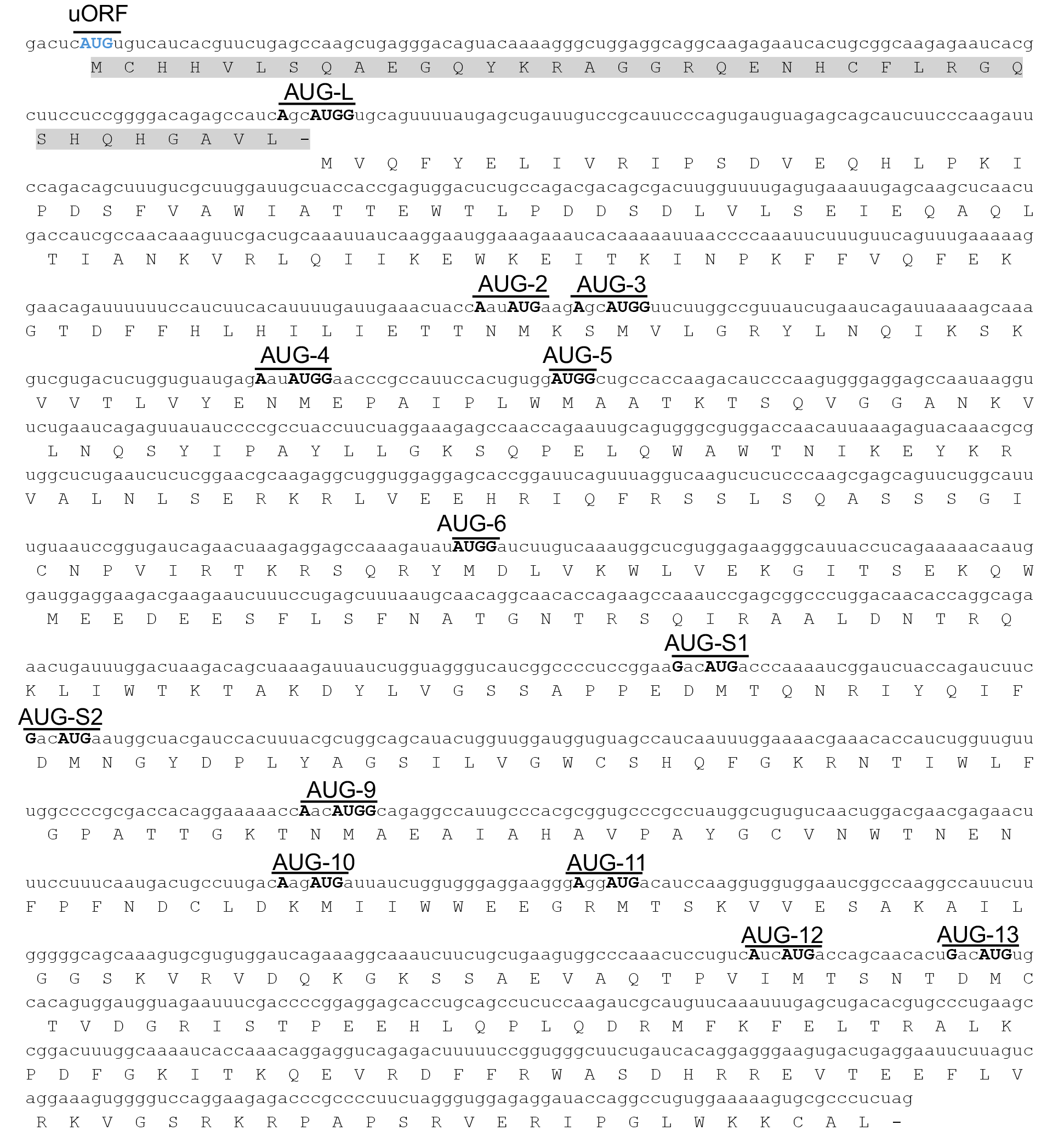

### Suplemental Figure 2

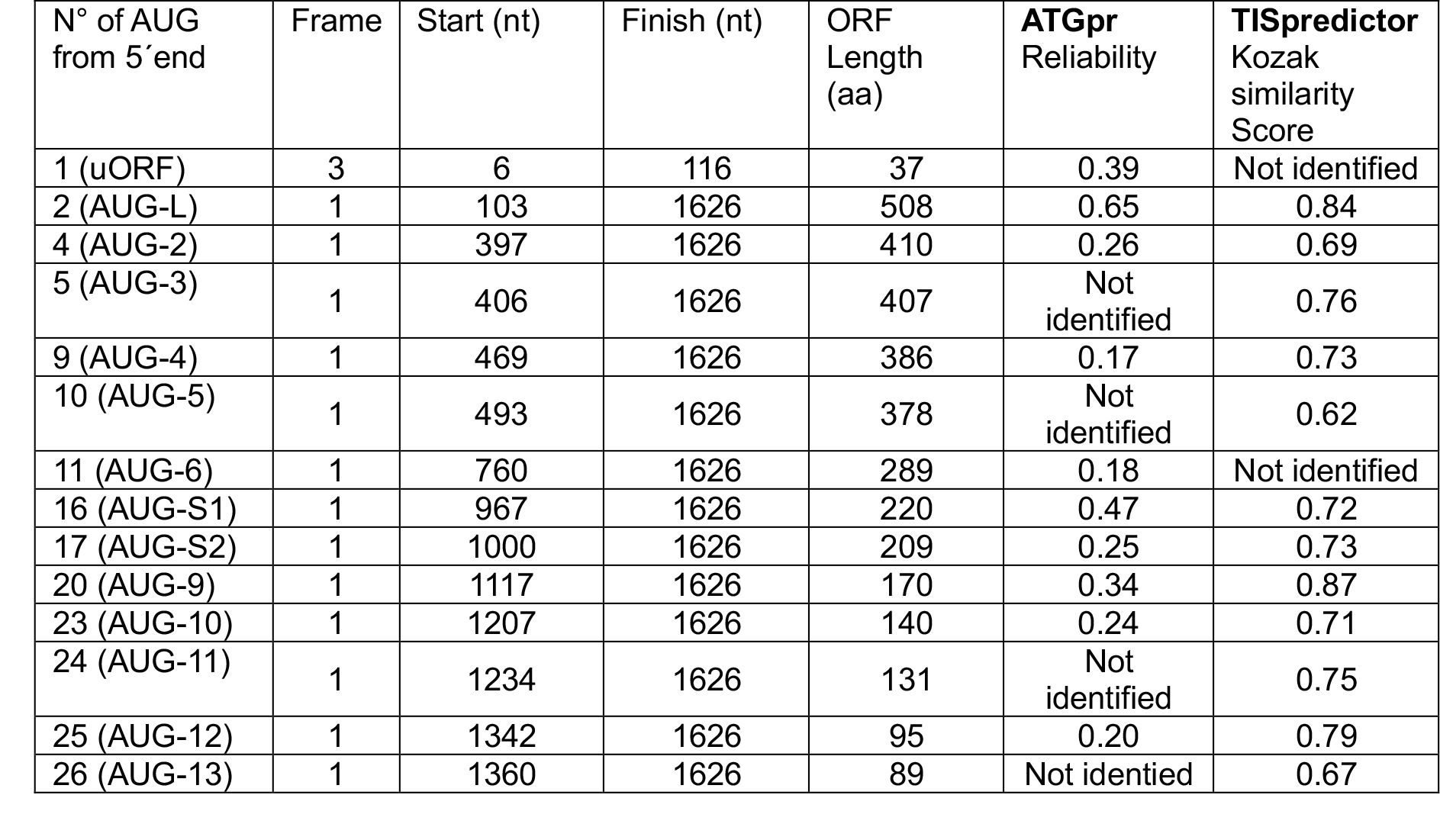
